# State-dependent Auditory Arousal Threshold in *Drosophila Melanogaster*

**DOI:** 10.64898/2026.12.28.777108

**Authors:** Johannes Wibroe, Davide Raccuglia

## Abstract

**Study Objectives:** Staying asleep while retaining the ability to wake to salient sounds is essential for survival, yet the neural mechanisms that set state- and saliency-specific arousal thresholds remain unclear. We therefore aimed at establishing a behavioral paradigm to determine auditory arousal thresholds in sleeping *Drosophila melanogaster* and identify molecular components that link sleep regulation and sensory filtering.

**Methods:** We developed a video-based closed-loop system (“Multifruit”) that automatically detects sleep and records locomotor responses. We performed proof of principle experiments with deaf flies demonstrating that flies use their “ears” (Johnston’s organ) to detect auditory salience.

**Results:** We show for the first time that *Drosophila* can be awoken by sound and detect auditory salience in their sleep. Arousal thresholds were higher in sleep than wakefulness and during sleep, flies were more readily awoken by courtship song than by noise. Global sedation with gaboxadol reduced awakening and slowed reaction times. Moreover, we demonstrate that short-sleeping mutants *inc* and *hk* have lowered auditory arousal thresholds during sleep.

**Conclusions:** We show that mutations that affect sleep regulation by shifting the excitation–inhibition balance also disrupt sensory filtering, mechanistically linking these phenomena and providing a tractable model with translational relevance for sleep fragmentation in neuropsychiatric disorders.

**Statement of Significance:** Healthy sleep requires staying asleep through unimportant sounds while remaining able to wake to meaningful ones. This sleep-dependent sensory filtering is disrupted in several neuropsychiatric conditions leading to sleep fragmentation and poor sleep quality. How the sleeping brain sets such selective thresholds is poorly understood. Here we developed a behavioral paradigm in Drosophila melanogaster that allows us to investigate the neural underpinnings of auditory arousal thresholds during sleep. We show that fruit flies, like mammals, raise their arousal threshold during sleep yet still awake preferentially to salient courtship song. Short-sleeping mutant flies lose this selective filtering, linking genes that regulate sleep to gating of sensory information. These findings open a tractable route toward understanding how adaptive sensory filtering during sleep could be restored rather than imposing broad sedation in underlying sleep pathologies.

## Introduction

Staying asleep for consolidated periods of time is essential for good health, but the ability to be woken up by an important sound is equally crucial. This phenomenon has been acknowledged in scientific literature since at least the 19^th^ century. German physician Burdach noted that unimportant sounds do not awaken a sleeping person, but the sound of a baby awakens a mother, or the sound of a mill stopping awakens a miller^1^. Across animals such as cats^2^, dogs^3^ and rodents^4,5^, important sounds wake up the sleeping animal, likely because it can be essential for survival. Despite its evolutionary importance and long-standing acknowledgement in the literature, this sensory filtering during sleep, and the ability of some stimuli to “break through” remains mysterious.

In the mammalian brain, the thalamus relays sensory information towards the cortex^6^ and acts as a state-dependent sensory filter that regulates brain state transitions from wakefulness to sleep and vice versa^7^. This process is disrupted in various neuropsychiatric disorders such as PTSD ^8,9^, and schizophrenia^10^ which manifests with fragmented sleep and lowered arousal thresholds. Recent research shows that patients suffering from psychosis display thalamic hyperconnectivity within the auditory cortex^11^ and impaired thalamo-cortical communication. However, the neural mechanism and molecular components that set saliency-specific arousal threshold remain to be elucidated.

At the molecular level, potassium channels have been shown to be involved in regulating arousal states and sleep/wake state transitions^12^. Interestingly, potassium channelopathies are linked to sleep disruption^13–15^ as well as schizophrenia^16,17^. Moreover, reduced levels of GABAergic signalling have been linked to sleep disruptions in both PTSD^18^ and schizophrenia^19^. Despite these advances in our understanding, pharmaceutical treatment of the fragmented sleep remains challenging as traditional sedatives often increase arousal thresholds excessively, making patients unable to wake up even in the presence of a threat or otherwise important stimulus^20–22^. Further research could help develop novel treatment methods, abandoning global sedation in favour of targeting more specific molecular players that specifically regulate sensory filtering during sleep.

In order to establish a behavioural paradigm that allows to identify neural mechanisms and key molecular players regulating sleep-dependent auditory filtering and arousal thresholds we employed the model organism *Drosophila melanogaster*. The sophisticated genetic toolbox and the much simpler neural anatomy in *Drosophila* makes it possible to uncover basic and conserved sleep regulatory mechanisms conserved in mammals^23^. For example, throughout the animal kingdom, GABA receptor activation promotes sleep and its antagonism leads to arousal ^24^. Similarly, the function of potassium channels is crucially involved in sleep regulation in *Drosophila*^25^.

Within the central complex of the *Drosophila* brain, the R5 network is functionally analogous to the mammalian thalamus. When sleep need increases, R5 neurons switch from tonic firing into a bursting mode^27^ which supports slow-wave synchronization with locomotion-promoting helicon cells^47^. More broadly, such network-level synchronization is thought to gate sensory input across different modalities during sleep, allowing the sleeping brain to remain selectively responsive to behaviourally important stimuli. In the olfactory domain, starved flies are found to wake up more easily from the smell of food^28^. These studies demonstrate that the brains of sleeping *Drosophila* remain able to identify important stimuli and propagate neural signals accordingly to wake up the sleeping organism which opens an avenue to investigate the neural mechanisms that link sleep regulation and saliency-dependent sensory filtering.

To study saliency during auditory awakening, we chose to use the male courtship song: In Drosophila, males attempt to attract females via a song they produce by extending and vibrating their wings^29^. When males are confronted with the courtship song of another male, they increase locomotor activity^30^ as the presence of another male might indicate rivalry and lead to activation of arousal systems in order to initiate fighting ^31^. Additionally, males have been found to produce wing song when attacking other males^32^, demonstrating the social and ecological importance of the male courtship song.

We therefore focused on the male courtship song as salient sensory stimulus and established a behavioural paradigm to investigate state-dependent auditory arousal threshold in *Drosophila*. We first validate in the awake fly that flies respond more readily to courtship song than to noise and that auditory saliency is detected through the Johnston’s organ. We then developed a closed-loop system in which sleep is automatically detected and subsequently a sound is played, and locomotor activity is recorded. We demonstrate that auditory arousal-thresholds in *Drosophila* are indeed lower for salient stimuli and further use sleep mutants to demonstrate the potential of this behavioural paradigm to identify molecular components that link sleep regulation and auditory arousal thresholds.

## Materials and methods

### Data collection software *Multifruit*

Locomotor activity was tracked using Multifruit, a novel custom-built open-source software (see also figure 1; https://github.com/johanneswibroe/multifruit/). The system captures frames from a Basler camera at 30 fps and identifies fly position via background subtraction and contour detection. Fly displacement is calculated as the distance between centroids in consecutive frames, converted to mm/s calibrated by imaging a ruler in the arena. Sleep is defined as [≥ 5 minutes] of continuous behavioural quiescence, consistent with the standard criterion in the field^33^. Following sleep detection, a 3-second buffer elapses before auditory stimulus is triggered automatically. For setting a movement threshold that indicates arousal, a minimum displacement threshold of 2 mm (20 pixels at 0.1 mm/pixel resolution) was applied; movements below this threshold were classified as sleep-compatible microbehaviors and not scored as arousal responses^34^. Parameters such as frame rate, movement threshold (velocity and displacement area), sleep criterion duration, and stimulus trigger delay are configurable through the software’s graphical interface.

**Figure 1.**
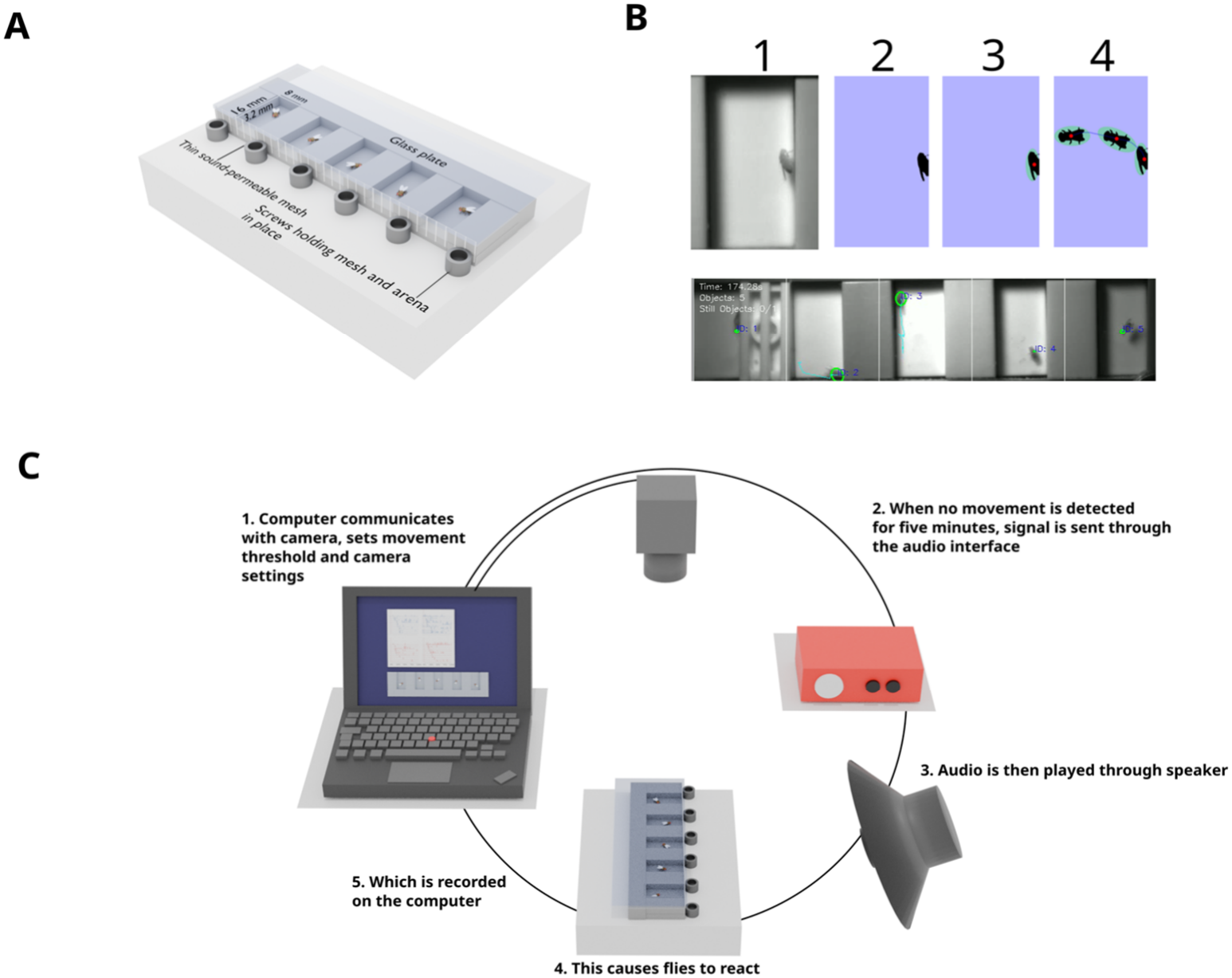
A closed loop behavioural paradigm to determine state-dependent auditory arousal thresholds in *Drosophila*. **A)** Schematic of behavioural arena. **B)** Graphical display of movement detection algorithm: (1) video is analysed frame by frame, (2) contours are identified, (3) centroid is determined (4) distance is calculated by measuring displacement of centroid. **C)** Schematic overview of closed-loop system, developed to detect sleep and analyse auditory arousal thresholds.

### Fly Husbandry

Flies were reared on standard cornmeal food in incubators at 25°C at a humidity of 60% and under a 12h:12h light-dark cycle. All flies used in the current study were males, between 3 and 10 days old. For genotypes, see supplementary Fig. 4.

### Setup

Setup consisted of a custom modular arena built out of LEGO, with 1-9 chambers containing flies, with one side left open facing the speakers, which was covered in a thin fabric mesh to allow sound to travel through. The arena was placed 12 cm from the speakers. Initial experiments **(Fig 2, A-C**, **Fig 3)** were carried out with a single fly in a chamber measuring, 8 mm wide and 64 mm long. For all other experiments **(Fig. 2D**, **4),** each chamber was 16 mm long, 8 mm wide and 3.2 mm tall (For details see **Fig. 1C**).

**Figure 2.**
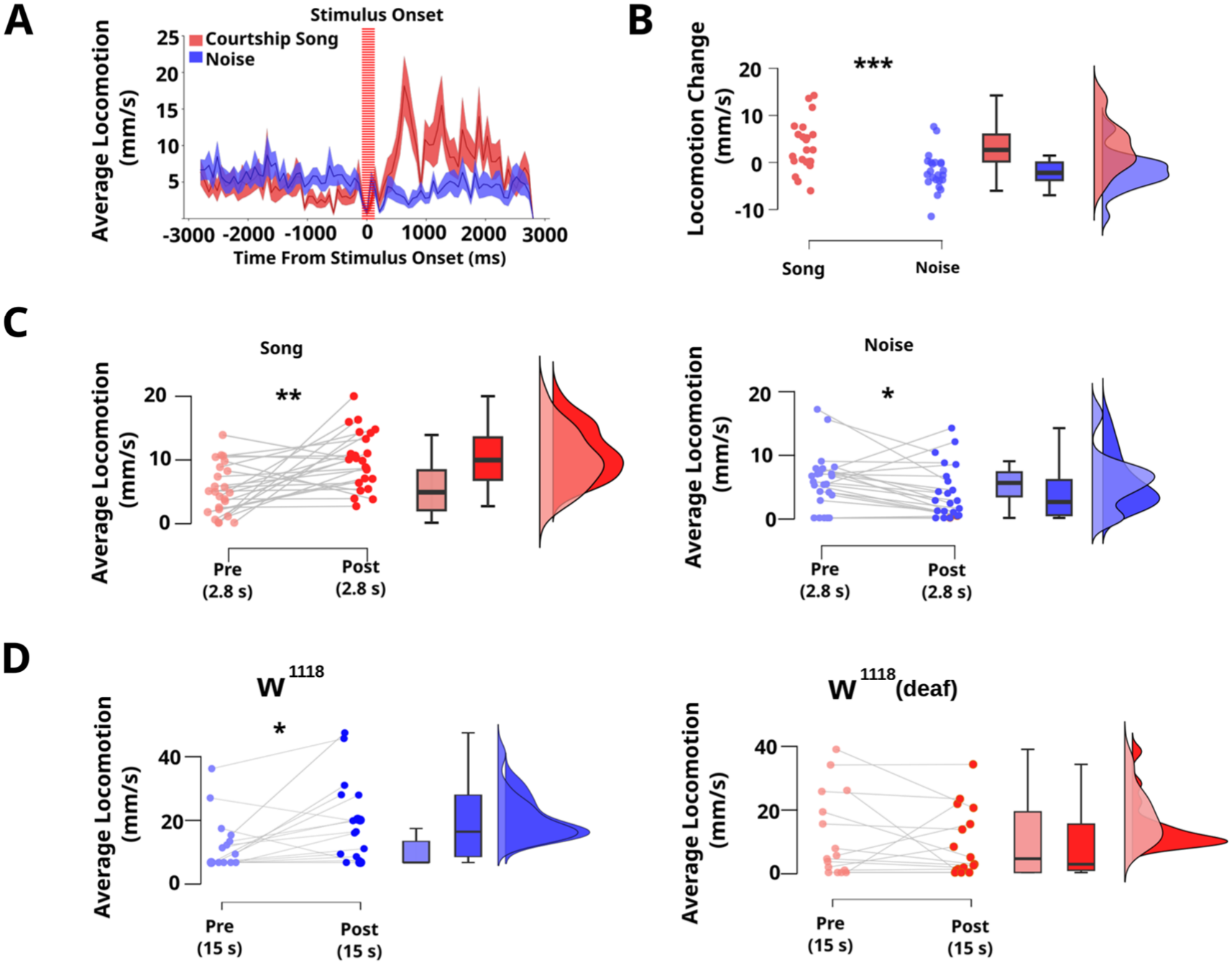
Auditory saliency is detected through the Johnston’s organ. **A)** Average locomotor response of awake male flies to a single bout of noise or courtship song. **B)** Change in locomotor activity following stimulus presentation (p < .001, n = 24 per group). **C)** Canton S males increased walking speed following courtship song and decreased following noise (p = .004 and p = .033 respectively, Holm-corrected; n = 24 per condition; comparison windows: 2.8 s pre- and post-stimulus onset). **D)** Intact w1118 males increased locomotor activity following 15 s of courtship song (p = .028, n = 17) while flies with removed aristae showed no change (p = .847, n = 18; Holm-corrected).

**Figure 3.**
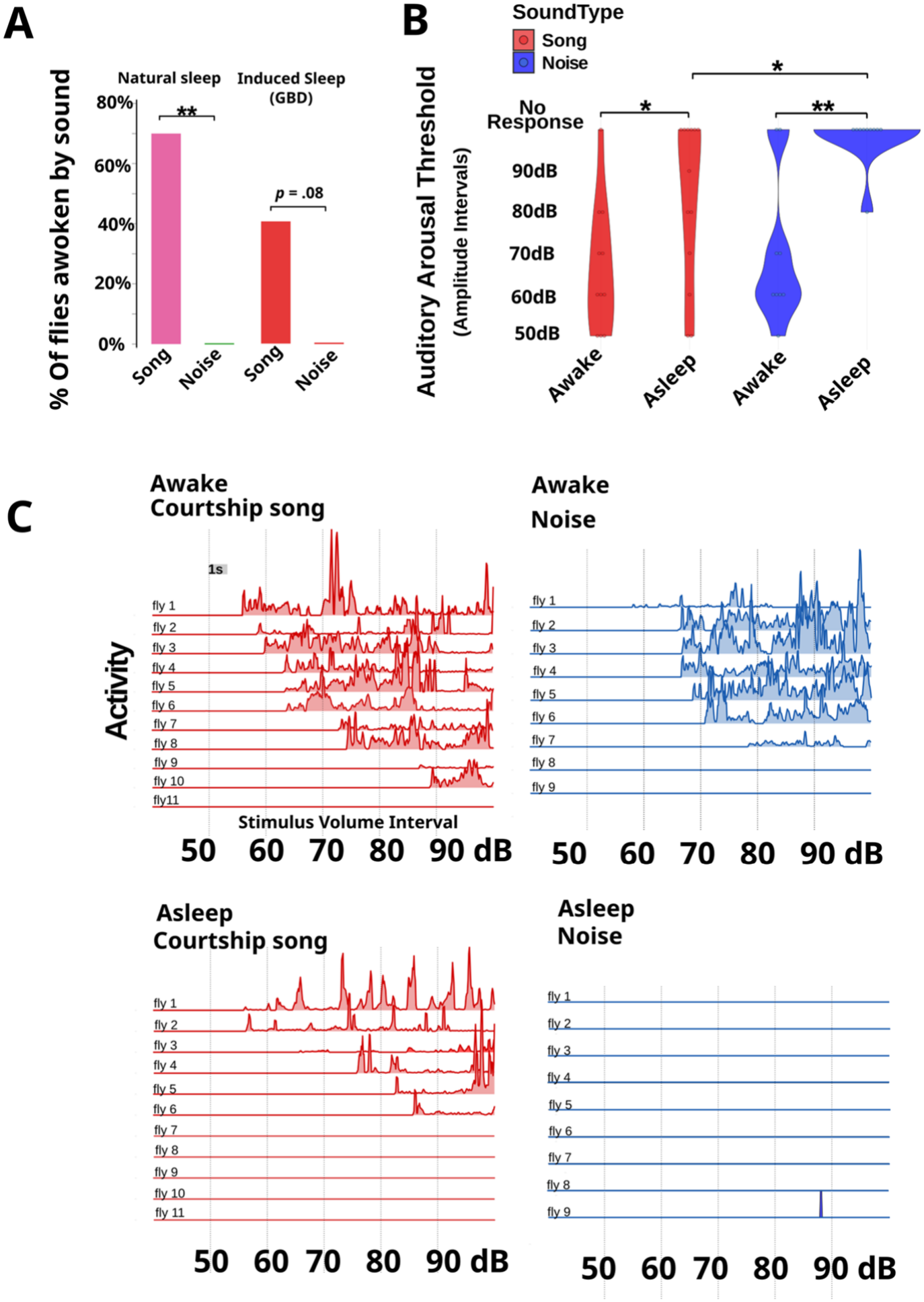
Saliency- and state-dependent auditory arousal thresholds. **A)** Percentage of Canton S males awoken by courtship song versus amplitude-matched pink noise during natural sleep at ∼90 dB (p = .003, n = 10 per group) and gaboxadol-induced sleep (p = .08, n = 10). **B)** Arousal thresholds were higher during sleep than wakefulness for both courtship song (p = .033) and noise (p = .002). During sleep, thresholds were higher for noise than for courtship song (p = .031). n = 9–13 per group. **C)** Locomotor activity across sleep states, stimulus types, and amplitude intervals.

**Figure 4.**
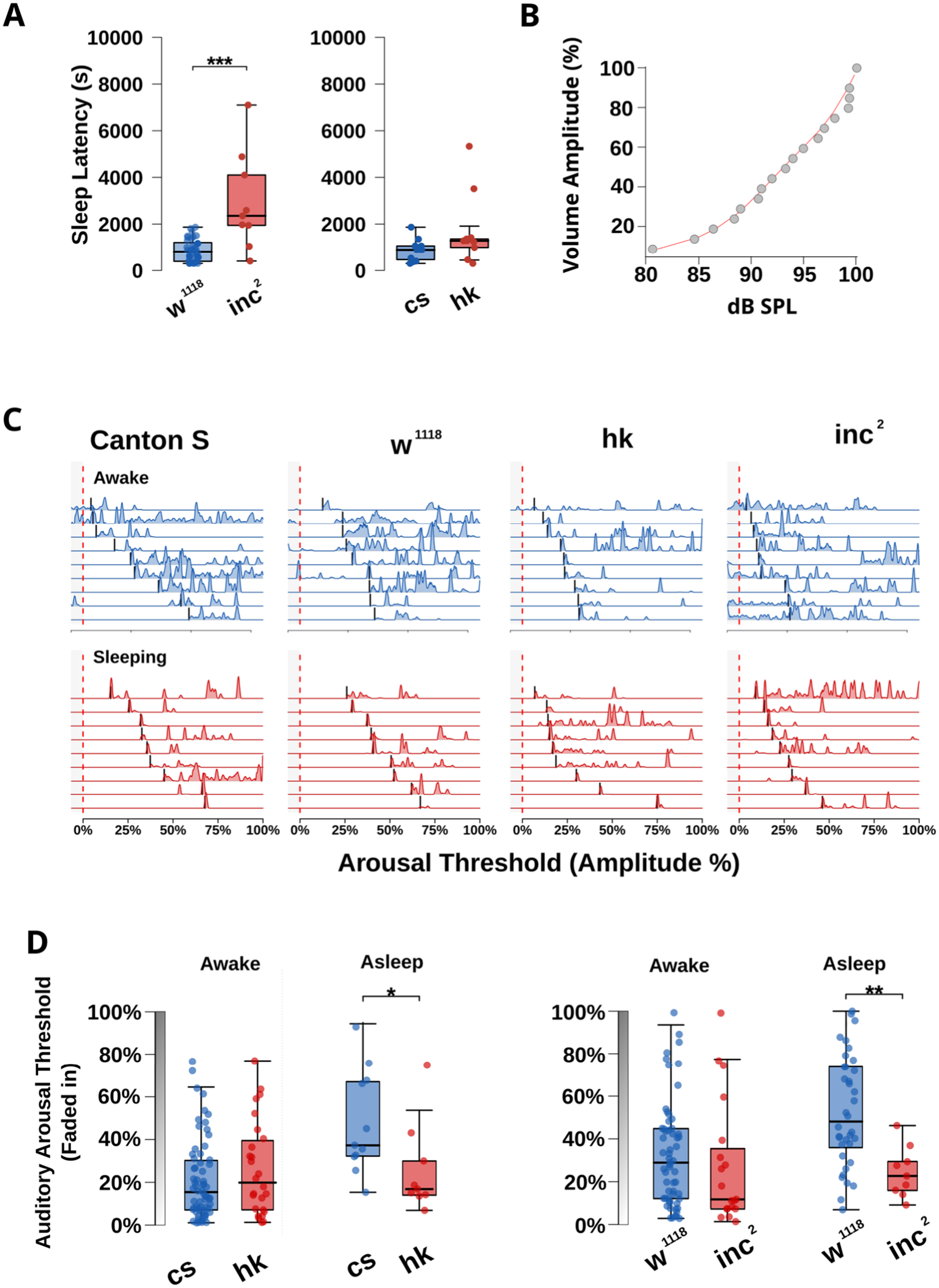
Absence of sleep-dependent increase in auditory arousal threshold in Drosophila sleep mutants reveal deficits in sensory filtering during sleep. **A)** Sleep latency after sleep deprivation was increased in *inc* mutants (p < .001, n = 9 and 36) but not in *hk* mutants (p = .172, n = 9 and 11). Mutant strains were compared to their respective genetic backgrounds. **B**) Percentage sound pressure levels used in subsequent panels. **C)** Representative locomotor traces for each genotype during sleep and wakefulness. **D)** *Hk* mutants (p = .433, n = 9 and 26; genotype × condition interaction: F(1,108) = 7.08, p = .009) and *inc* mutants (p = .369, n = 9 and 19; genotype × condition interaction: F(1,119) = 4.09, p = .045) showed no sleep-specific increase in auditory arousal threshold while respective controls did (Canton S: p = .001, n = 11 and 66; w1118: p = .001, n = 36 and 61).

### Protocol

To ensure maximum sleep pressure, sleep was measured following overnight mechanical sleep deprivation for 16 hours (Zeitgeber time, ZT12-ZT4) in vials with standard food, 10-20 flies per vial, using a 2 s mechanical stimulus randomised within a 20 second window, using an analogue Multi-Tube Vortexer (VX-2500, VWR) controlled by TriKinetics acquisition software. Experiments were performed between ZT4 and ZT12. For experiments involving Gaboxadol (**Fig. 3A**), flies were kept for 24 hours on a standard dose of 0.1mg gaboxadol per millilitre of food^35,36^.

### System Validation (Fig. 2)

To validate our assay, we first aimed to replicate a known literature finding with flies during wakefulness: Males increase locomotor activity in response to courtship song and decrease locomotor activity in response to noise^37^. We did so by playing a single 2.8 second bout of courtship song or noise at approximately 90 dB (**Fig.2 A-C**). To further validate if the flies were hearing the sound, we played a continuous loop of courtship song for 15 seconds at approximately 100 dB to flies which either had intact auditory organs or had had their aristae removed (**Fig 2.D**).

### Saliency Detection During Sleep (Fig. 3)

To test if flies were more likely to be awoken by salient sound, we detected sleep in a single Canton S male at a time, and played it a single bout of either 2.8 seconds of courtship song or noise at approximately 90dB (**Fig. 3A).**

To investigate differences in threshold needed during sleep and wakefulness across salient and non-salient stimuli we detected 5 seconds of quiescence for awake flies and 5 minutes of quiescence for sleeping flies before playing them 5 bouts of either noise or courtship song at 2.8 seconds long intervals of approximately 50, 60, 70, 80 and 90 dB.

### Molecular Disruption and Arousal Threshold (Fig. 4)

To investigate differences in reaction thresholds across states in more detail, we faded the volume in continuously from 0 to approximately 100 dB to flies which were either awake and freely moving or which were asleep. For sleeping flies which were awoken, we recorded the amplitude at the point of movement initiation. For instance if the fly started moving at 30% amplitude, it had an arousal threshold of 30% amplitude, corresponding to approximately 89 dB. For flies which were awake, a reaction was quantified as a 2 SD change in locomotor activity in mm/s.

### Data Availability

All processed and raw numerical data will be made available. Annotated and unannotated videos are available on request. Software available on github (https://github.com/johanneswibroe/multifruit/).

### Use of Large Language Models

The authors used Claude^38^ to assist with code development during preparation of this work, verified against JASP^39^.

### Animal Ethics Declaration

All experiments were in line with German and EU directives on uses of animals for scientific purposes. As *Drosophila* are invertebrates, no institutional ethics committee approval was required for this study.

### Statistical analysis System Validation (Fig. 2)

For initial experiments to validate our assay **(Fig.2A-C)** we carried out repeated measures ANOVA and post-hoc tests with Holm correction. Pre and post stimulus-presentation average locomotor activity per fly were used as the repeated measures factor and stimulus type (courtship song vs noise) was used as the between subjects variable.

For further validation experiments (**Fig.2D**) we used a repeated measures ANOVA and post-hoc tests with Holm correction. Pre and post stimulus-presentation average locomotor activity per fly was used as repeated measures factor, and hearing ability (normal vs deaf) was used as between-subjects variable. One outlier from each group was excluded for abnormally fast locomotor activity, indicating duress and inability to respond to stimuli.

### Saliency Detection During Sleep (Fig 3)

For experiments investigating likelihood of a fly being awoken by courtship song or noise **(Fig 3A)**, Fisher’s exact test was carried out with a binary dependent variable (whether the fly woke up or not) and stimulus type (courtship song vs noise) as the independent variable.

For experiments investigating interplay between stimulus type and arousal threshold **(Fig 3B)**, As threshold distributions deviated from normality in three of four groups (Anderson-Darling, all p < .05) and showed heterogeneous variance across groups (Fligner-Killeen χ²(3) = 8.88, p = .031), group differences were assessed with a cumulative-link ordinal regression model. Data was analysed using an ordinal logistic regression model with non-parametric Wilcoxon Rank Sum test post-hoc analysis. Six possible responses were coded into the regression model, corresponding to five amplitude intervals, and no response coded in as the top possible arousal threshold category, as has been done in human literature^40^

### Molecular Disruption and Arousal Threshold (Fig. 4)

For experiments looking at interplay between state and genotype we, used a two-way ANOVA and post hoc tests with Holm correction, with % amplitude at reaction point as the dependent variable, and state (sleep vs wake) and genotype (*hk* vs canton s and *inc* vs w1118) as independent variables.

## Results

### Auditory saliency is detected through the Johnston’s organ

To establish a behavioural paradigm that allows to investigate state-dependent auditory arousal thresholds, we custom-built an arena **(Fig. 1A, Supplementary Fig. 1A)** and used a modified open-source motion detection algorithm to analyze locomotor parameter **(Fig. 1B).** Creating a closed-loop system **(Fig. 1C)** and customized processing pipeline **(Supplementary Fig. 1B)** allowed us to detect brain states of single flies (awake or asleep) and automatically play either courtship song or amplitude matched noise (**Supplementary Fig. 1 C**).

In initial experiments, we validated that male wild-type flies (Canton S) selectively respond to auditory salience **(Fig 2A, B),** as they increase locomotor activity after hearing a single bout of courtship song (pre-onset: 5.23 ± 4.02 mm/s; post-onset: 9.99 ± 4.52 mm/s; paired t(23) = −3.48, p = .004, Holm-corrected, d = 0.71, n = 24) and decrease locomotor speed when presented with amplitude and length-matched noise (pre-onset: 5.79 ± 4.48 mm/s; post-onset: 3.92 ± 4.28 mm/s; t(23) = 2.26, p = .033, Holm-corrected, d = 0.46, n = 24 **(Fig 2C)**. Moreover, we show that only flies with intact aristae respond to the courtship song (hearing w1118: pre-onset 0.50 ± 0.80 mm/s, post-onset 1.21 ± 1.24 mm/s; t(16) = −2.76, p = .028, Holm-corrected, d = 0.67, n = 17), while flies with surgically removed aristae showed no response (deaf w1118: pre-onset 1.03 ± 1.22 mm/s, post-onset 1.10 ± 1.47 mm/s; t(17) = −0.20, p = .847, d = 0.05, n = 18), validating that within our behavioural setup, flies detect salient sounds with their Johnston’s organs.

### Saliency and threshold-dependent awakening from auditory stimuli

In the next experiment, we investigated how sleeping flies respond to auditory stimuli. Following 16 hours of sleep deprivation, we waited until flies fell asleep within our behavioral setup and played them a single bout of courtship song or noise at approximately 90 dB. Sleeping flies were far more likely to be woken up by the courtship song than by amplitude matched noise (70%, n = 10 vs. 0%, n = 10, Fisher’s exact test, p = .003, Cramér’s V = 0.67) **(Fig. 3 A)**, suggesting that *Drosophila* can detect auditory saliency during sleep. Moreover, we can show that sleeping flies have slowed down reaction times compared to awake flies, further substantiating that the flies are indeed asleep **(Supplementary Fig. 2A, B).**

When given the GABA agonist Gaboxadol, fewer flies awoke when presented with courtship song, demonstrating that a global inhibition dampens gating of sensory stimuli during sleep (40%, n = 10 vs. 0%, n = 10 Fisher’s exact test, p = .08, Cramér’s V = 0.47) **(Fig. 3 A)**. This is in line with our finding, that Gaboxadol induced sleep further slows down reaction time compared to natural sleep **(Supplementary Fig. 2A, B)**.

To determine auditory arousal thresholds during different brain states, we presented courtship song and pink noise at five amplitude levels spanning approximately 50–90 dB to awake and sleeping Canton S males **(Fig. 3B)**. Sleep state was a strong predictor of arousal threshold (β = 2.38, SE = 0.67, z = 3.56, p < .001, McFadden’s pseudo-R² = 0.131, Nagelkerke pseudo-R² = 0.348), with sleeping flies requiring a significantly louder sound to react than awake flies, for both courtship song (sleeping n = 13, awake n = 11; FDR-corrected post hoc: z = −2.14, p = .033) and noise (sleeping n = 10, awake n = 9; z = −3.04, p = .002) (Fig. 3B, C). Within the sleeping condition, arousal thresholds were significantly lower for courtship song than for noise (Wilcoxon W = 91.5, p = .031, Cliff’s δ = 0.46, 95% CI [0.07, 0.73] sleeping courtship n = 13, sleeping noise n = 10, awake courtship n = 11, awake noise n = 9.) showing that flies can detect sensory saliency in their sleep. We therefore established a behavioral paradigm that allows to investigate the neural underpinnings of saliency detection and brain state transitions.

### Auditory arousal thresholds in *Drosophila* sleep mutants reveal deficits in sensory filtering during sleep

In the next experiment, we set out to investigate the auditory arousal thresholds for insomniac (*inc*) mutants which have normal circadian rhythmicity but heavily fragmented sleep patterns^41^. Inc flies carry a mutation in the gene encoding an adaptor protein for the Cullin-3 (Cul3) ubiquitin ligase complex, linking protein degradation pathways to sleep regulation^42^. We also tested short-sleeping *Hyperkinetic (hk)* flies which have a loss-of-function mutation that disrupts the β subunit of Shaker potassium channels^43^. Interestingly, we found that following sleep deprivation *inc* mutants needed much longer to fall asleep in our behavioral setup (*inc* vs. w1118: Mann-Whitney W = 37.0, Holm-corrected p < .001, n = 9 and 36), while the sleep latency of *hk* mutants was only marginally increased (*hk* vs. Canton S: W = 31.0, p = .172, n = 9 and 11) (**Fig. 4A**).

To determine the arousal threshold, we played a continuous courtship song with sound amplitude fading in to approximately 100 dB over a 15 second period (**Fig. 4B**). We found that only control flies needed a louder stimulus during sleep compared to wakefulness while auditory responsiveness in short-sleeping mutants *inc* and *hk* was unaltered **(Fig. 4C, D).** (Canton S: sleeping 47.83 ± 24.18% vs. awake 19.20 ± 18.78%; Mann-Whitney W = 121.0, Holm-corrected p = .001, d = 1.47 [0.79, 2.14], n = 11 and 66; w1118: sleeping 52.91 ± 26.00% vs. awake 31.79 ± 24.82%; W = 615.0, p = .001, d = 0.84 [0.41, 1.27], n = 36 and 61). This finding suggests that the sleep phenotypes observed in *hk* and *inc* mutants might be linked to disrupted sensory filtering. Moreover, we demonstrate how our behavioral paradigm can be utilized to identify molecular players that link sleep regulation and sensory filtering.

## Discussion

### Auditory Saliency

The ability to selectively respond to stimulus of importance, is a fundamental part of cognition and behaviour. It is inherently reliant on widely distributed physiological processes from sensory organs reacting to the physical signatures of the sound, to neuronal pattern recognition structures which can trigger locomotion-promoting neurons. In *Drosophila*, the Johnston’s organ is specialized to detect the pulse and sine mode frequencies characteristic to the male courtship song^44, 45^. Within the brain, pulse preferring excitatory neurons function as an auditory pattern recognition system that is fine-tuned to respond to the conspecific inter-pulse interval^46^. In this work, we established a closed-loop behavioural paradigm to investigate auditory saliency in *Drosophila* (**Fig. 1**, **2**). We show that awake flies respond more readily to courtship song compared to noise and that during sleep auditory arousal thresholds are lowered for salient stimuli **(Fig. 3)**. At the network-level, these findings couple central pattern-recognition neurons to arousal-mediating neural networks. How arousal thresholds are set remains unknown - our work lays the foundation to discover the neural interactions necessary for saliency-specific transition into wakefulness.

### Heightened arousal threshold during sleep

Our finding that auditory arousal thresholds are elevated during sleep compared to wakefulness **(Fig. 3**, **4)**, demonstrates for the first time state-dependent sensory filtering in the auditory domain in *Drosophila*. This indicates that the brain of a fly remains able to detect auditory salience patterns during sleep and selectively gates salient or high-amplitude sound while filtering out low-amplitude sound. We have recently shown how slow-wave activity in specific neural circuits in *Drosophila* creates a sensory filter that promotes staying asleep when confronted with visual stimuli^47^. Synchronization of slow-wave activity between different neural circuits, namely the sleep drive mediating R5 network and the locomotion promoting helicon cells, establishes a neural filter beyond the visual modality^47^. Indeed, we have recently shown that downregulation of GABAergic input into the helicon cells reduces slow-wave activity and increases sleep latency as well as the likelihood to respond to sound^26^, directly linking this neural filter to the gating of sound. The auditory pattern recognition neurons which are specialised for courtship song are widely distributed through different cellular structures in the *Drosophila* brain, including the anterior ventrolateral protocerebrum^46^ which is tightly linked with the R5+Helicon network^48^. The neural filter might be broken by excitatory pattern recognition neurons counteracting the inhibitory tone generated by predominantly GABAergic R5 neurons^47^. Future work will determine how precisely pattern recognition neurons may interact with arousal mediating neurons to modulate the functional architecture of neural filters.

### From sleep mutants to clinical implications in sleep fragmentation

To probe how reduced GABAergic signalling and potassium-channel dysfunction shape auditory arousal thresholds, we turned to short-sleeping mutants whose sleep phenotypes are well characterised. In *Insomniac* (*inc*) mutants sleep is heavily fragmented and sleep duration is severely reduced^41^. Inc is a BTB/POZ adaptor for the Cullin-3 (Cul3) ubiquitin-ligase complex, directly linking protein degradation pathways to the neural mechanisms of sleep regulation^41,42,49^. *Hyperkinetic* (*hk*) encodes the Kvβ modulatory subunit of the Shaker potassium channel and its loss-of-function mutation leads to reduced sleep^43^. Our data show that in *inc* and *hk* sleep disruption extends to the sensory domain. While only *inc* mutants showed increased sleep latency, both mutants showed no increase in auditory arousal threshold from wakefulness to sleep (**Fig. 4**). This links general sleep regulation to sensory gating of salient stimuli and demonstrates that both mutants converge in this deficit, likely through shifting the excitation-inhibition balance.

Loss-of-function mutation of *hk* reduces potassium channel-mediated hyperpolarization and elevates neuronal excitability^43,50,51^. Mutations in *inc*, in turn, are associated with reduced GABAergic signaling and therefore also increase neuronal excitability^36^. Interestingly, manipulation of GABAergic tone bidirectionally modifies *inc* sleep phenotypes^40^. As the R5-mediated sensory filter in *Drosophila* is built on GABAergic input^26^ any shift toward excitation might erode the inhibitory architecture that filters sensory information during sleep.

A shift in excitation-inhibition is also crucially involved in human sleep pathophysiology. CUL3 mutations are implicated in autism, developmental delay and schizophrenia, frequently accompanied by sleep disturbances^53^. CUL3 deficiencies are also linked to reduced GABAergic signaling which manifests in social and anxiety-related phenotypes^54^. In mammals, potassium channels are required for normal slow-wave sleep^55^ and mutations often lead to hyperexcitable neural circuits. Accordingly, potassium channelopathies in humans are linked to schizophrenia^16,17^, autism^56^ and PTSD^57,58^, which are accompanied by fragmented sleep^59–61^ and by impaired sensory gating,^10,62,63^ demonstrating that the channel function with respect to sleep regulation is largely conserved.

Taken together, our results position the excitation-inhibition balance as a core theme that link sleep regulation and sensory filtering. When inhibitory tone is reduced, the sleeping brain loses its capacity to selectively filter sensory information which leads to sleep fragmentation. Our results imply how traditional sedatives shift the balance towards inhibition which suppresses behavioral responsiveness and blunts the ability to wake to important stimuli. Restoring the excitation–inhibition balance, rather than imposing global inhibition, could in principle re-establish a functional sensory filter that consolidates sleep while preserving adaptive awakening. Future work combining the closed-loop paradigm established here with targeted genetic manipulation of specific networks will be needed to understand how to specifically restore sensory filtering in underlying sleep pathologies.

## Acknowledgements

The authors thank Anne von Phillipsborn for providing the audio file of *Drosophila* courtship song

## Funding information

This project was supported by the Deutsche Forschungsgemeinschaft (grant 462539941 to Davide Raccuglia).

---

**Supplementary Figure 1.**
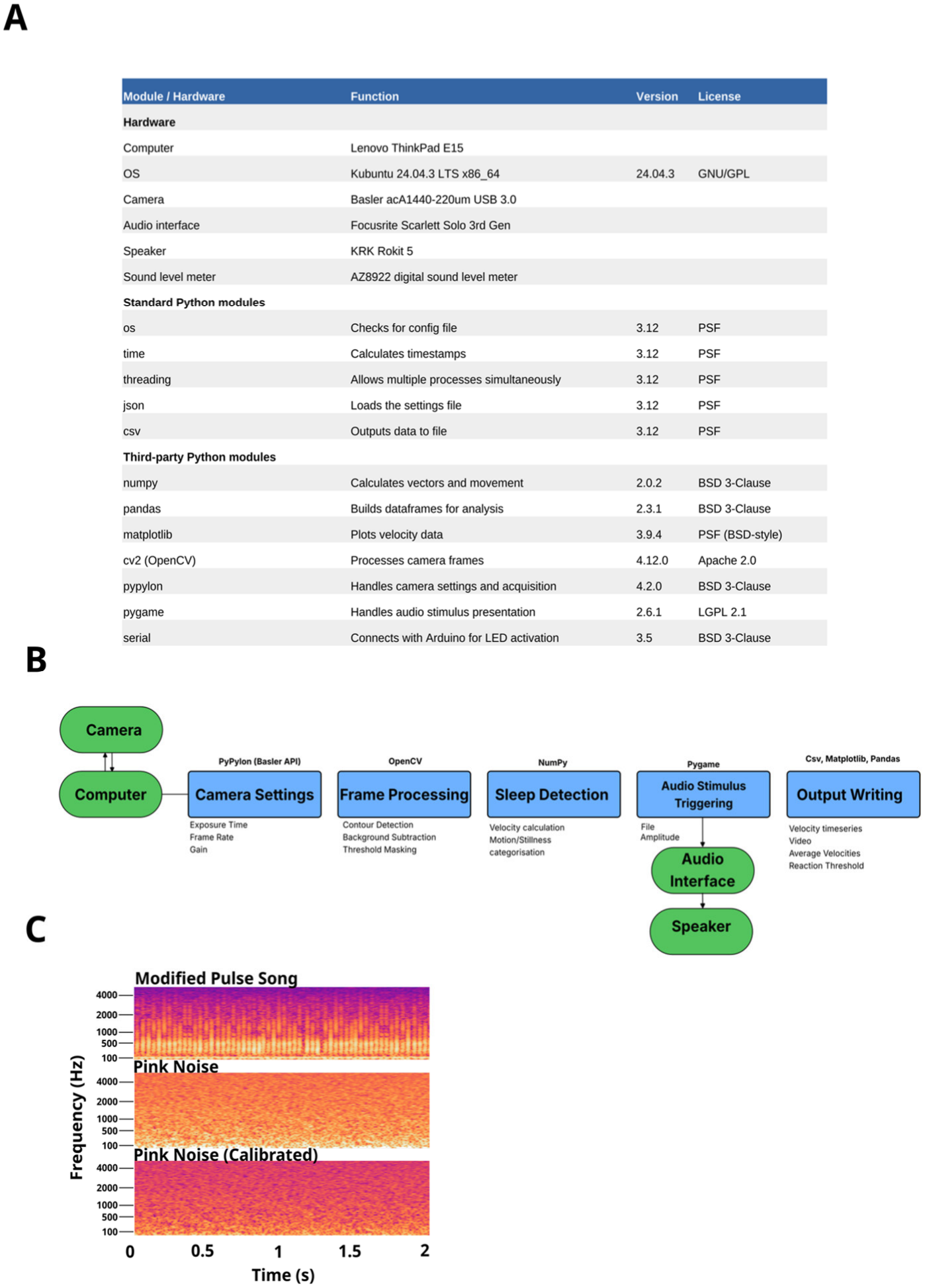
**A)** Overview of open-source python modules used for the Multifruit tracking software. **B)** Schematic of processing pipeline. **C)** Spectrograms of auditory stimuli. Top shows the pulse song, modified to be a continuous loop. The middle shows raw generated pink noise, and the bottom shows the pink noise after we calibrated it to match the amplitude of the pulse song, measured at the fly chamber. Colour scale represents relative amplitude. The presence of overlapping low-frequency content in both stimuli ensures that any difference in arousal probability between conditions reflects stimulus saliency rather than just audibility.

**Supplementary Figure 2.**
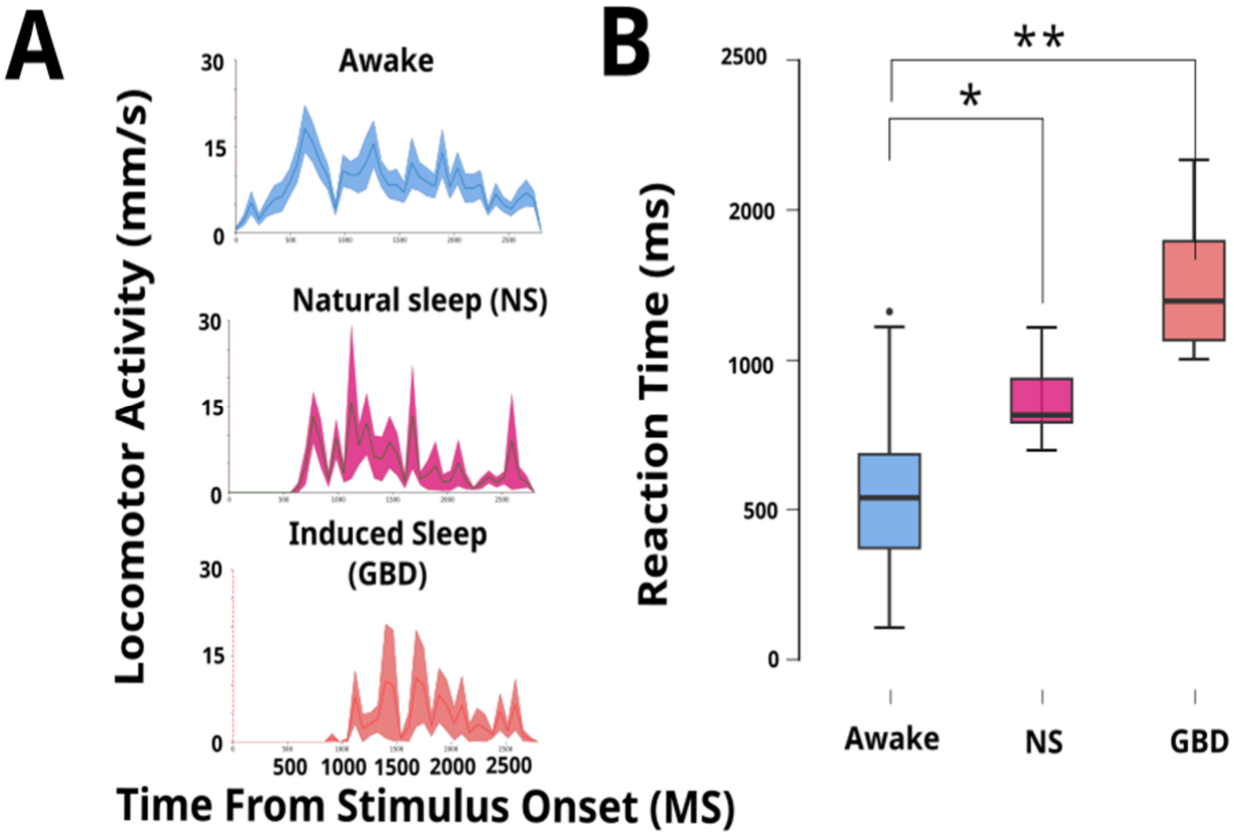
Auditory reaction times are prolonged during sleep. **A)** Locomotor activity across states following stimulus presentation. **B** Reaction times were longer during natural sleep than wakefulness (p = .012), and longest during gaboxadol-induced sleep (p = .012, Holm-corrected). Median response times were shortest during wakefulness (509 ms, n = 21), intermediate during natural sleep (785 ms, n = 7), and longest during gaboxadol-induced sleep (1167 ms, n = 4).

**Supplementary Figure 3.**
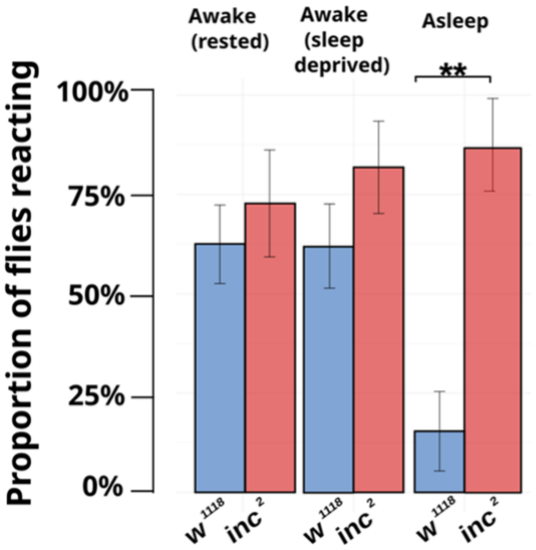
Changes in auditory arousal in *insomniac* mutants are specific to sleep. During sleep, *inc* mutants were more likely to wake upon presentation of courtship song than w1118 controls (90% vs. 18%, p = .002, n = 10 and 11). No difference was observed during rested wakefulness (73% vs. 63%, p = .709, n = 11 and 15) or sleep-deprived wakefulness (82% vs. 62%, p = .425, n = 11 and 21).

**Supplementary Figure 4.**
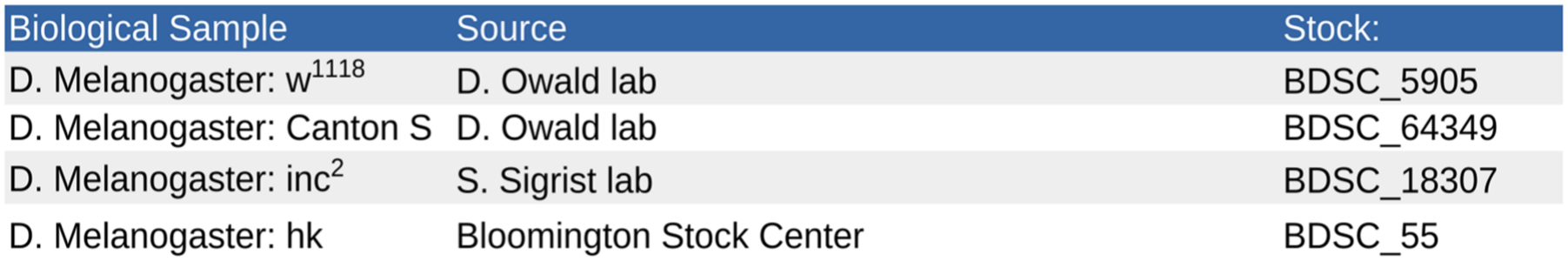
Overview of key genetic resources used.

## Abbreviations

ANOVA: analysis of variance
BTB: Broad-Complex, Tramtrack, and Bric-à-brac
CI: confidence interval
Cul3: Cullin-3
CUL3: Cullin-3 (human gene designation)
dB: decibels
FDR: false discovery rate
fps: frames per second
GABA: gamma-aminobutyric acid
hk: hyperkinetic
inc: insomniac
JASP: Jeffreys’s Amazing Statistics Program
Kvβ: voltage-gated potassium channel β-subunit
mm/s: millimeters per second
POZ: poxvirus and zinc finger
PTSD: post-traumatic stress disorder
R5: ring neuron 5 (Drosophila sleep-promoting network)
SD: standard deviation
SE: standard error
ZT: Zeitgeber time

## Notes

### Competing Interest Statement

The authors have declared no competing interest.

## References

1. Burdach KF. Die Physiologie als Erfahrungswissenschaft. L. Voss; 1830.

2. Rowland V. Differential electroencephalographic response to conditioned auditory stimuli in arousal from sleep. Electroencephalogr Clin Neurophysiol. 1957;9(4):585–594. doi:10.1016/0013-4694(57)90081-0

3. Tannenbaum PL, Stevens J, Binns J, et al. Orexin receptor antagonist-induced sleep does not impair the ability to wake in response to emotionally salient acoustic stimuli in dogs. Front Behav Neurosci. 2014;8. doi:10.3389/fnbeh.2014.00182

4. Halperin JM, Iorio LC. Responsivity of rats to neutral and danger-signaling stimuli during sleep. Behavioral and Neural Biology. 1981;33(2):213–219. doi:10.1016/S0163-1047(81)91651-4

5. Twyver HV, Garrett W. Arousal threshold in the rat determined by “meaningful” stimuli. Behavioral Biology. 1972;7(2):205–215. doi:10.1016/S0091-6773(72)80200-1

6. McCormick DA, Bal T. Sensory gating mechanisms of the thalamus. Current Opinion in Neurobiology. 1994;4(4):550–556. doi:10.1016/0959-4388(94)90056-6

7. Gent TC, Bassetti CL, Adamantidis AR. Sleep-wake control and the thalamus. Current Opinion in Neurobiology. 2018;52:188–197. doi:10.1016/j.conb.2018.08.002

8. El-Solh AA, Lawson Y, Wilding GE. Impact of low arousal threshold on treatment of obstructive sleep apnea in patients with post-traumatic stress disorder. Sleep Breath. 2021;25(2):597–604. doi:10.1007/s11325-020-02106-0

9. Ohayon MM, Shapiro CM. Sleep disturbances and psychiatric disorders associated with posttraumatic stress disorder in the general population. Comprehensive Psychiatry. 2000;41(6):469–478. doi:10.1053/comp.2000.16568

10. Kisley MA, Olincy A, Robbins E, et al. Sensory gating impairment associated with schizophrenia persists into REM sleep. Psychophysiology. 2003;40(1):29–38. doi:10.1111/1469-8986.00004

11. Baran B, Denis D, Mylonas D, et al. Sleep and wake markers of thalamocortical functioning in early-course psychosis and first-degree relatives. Schizophr. 2026;12(1):40. doi:10.1038/s41537-026-00735-0

12. Constantino NJ, Carroll CM, Williams HC, et al. ATP-sensitive potassium channels alter glycolytic flux to modulate cortical activity and sleep. Proceedings of the National Academy of Sciences. 2025;122(8):e2416578122. doi:10.1073/pnas.2416578122

13. D’Adamo MC, Liantonio A, Rolland JF, Pessia M, Imbrici P. Kv1.1 Channelopathies: Pathophysiological Mechanisms and Therapeutic Approaches. Int J Mol Sci. 2020;21(8):2935. doi:10.3390/ijms21082935

14. Barone DA, Krieger AC. Sleep disturbances in voltage-gated potassium channel antibody syndrome. Sleep Medicine. 2016;21:171–173. doi:10.1016/j.sleep.2015.11.012

15. Setzu MD, Casu MA, Mocci I, et al. Restoring brain wiring, mobility, sleep, and lifespan with a novel repurposed modulator of voltage-gated K+ channels: an emerging perspective for channelopathies. J Transl Med. 2026;24(1):254. doi:10.1186/s12967-025-07609-6

16. Tainmont A. A theory on prefrontal dysfunction contributing to psychosis and other schizophrenia symptoms mediated by open potassium and hyperpolarization-activated cyclic nucleotide-gated channels. Brain Science Advances. 2025;11(2):BSA.2024.905006. doi:10.26599/BSA.2024.905006

17. Musselman M, Huynh E, Kelshikar R, Lee E, Malik M, Faden J. Potassium channel modulators and schizophrenia: an overview of investigational drugs. Expert Opin Investig Drugs. 2023;32(6):471–477. doi:10.1080/13543784.2023.2219385

18. Meyerhoff DJ, Mon A, Metzler T, Neylan TC. Cortical Gamma-Aminobutyric Acid and Glutamate in Posttraumatic Stress Disorder and Their Relationships to Self-Reported Sleep Quality. Sleep. 2014;37(5):893–900. doi:10.5665/sleep.3654

19. Kantrowitz J, Citrome L, Javitt D. GABAB Receptors, Schizophrenia and Sleep Dysfunction. CNS Drugs. 2009;23(8):681–691. doi:10.2165/00023210-200923080-00005

20. Bonnet MH, Webb WB, Barnard G. Effect of flurazepam, pentobarbital, and caffeine on arousal threshold. Sleep. 1979;1(3):271–279. doi:10.1093/sleep/1.3.271

21. Drake CL, Kalmbach DA, Cheng P, et al. Can the Orexin Antagonist Suvorexant Preserve the Ability to Awaken to Auditory Stimuli While Improving Sleep? Journal of Clinical Sleep Medicine: JCSM: Official Publication of the American Academy of Sleep Medicine. 2019;15(9):1285. doi:10.5664/jcsm.7920

22. Johnson LC, Spinweber CL. Benzodiazepine effects on arousal threshold during sleep. In: 1983. doi:10.1037/e476072008-001

23. Zhao Y, Zhang K, Bian H, et al. Sleep regulation in Drosophila: a review of neural circuits and genetics. Front Neurosci. 2026;20. doi:10.3389/fnins.2026.1750211

24. Agosto J, Choi JC, Parisky KM, Stilwell G, Rosbash M, Griffith LC. Modulation of GABAA receptor desensitization uncouples sleep onset and maintenance in Drosophila. Nat Neurosci. 2008;11(3):354–359. doi:10.1038/nn2046

25. Kodirov SA. Functioning of K channels during sleep. Arch Insect Biochem Physiol. 2022;110(2):e21884. doi:10.1002/arch.21884

26. Brodersen CB, Wibroe J, Shakespeare LM, Owald D, Krohn K, Raccuglia D. An inhibitory feedback circuit mediating sleep need and sensory gating in Drosophila. bioRxiv. Preprint posted online November 17, 2025:2025.11.17.688806. doi:10.1101/2025.11.17.688806

27. Raccuglia D, Huang S, Ender A, et al. Network-Specific Synchronization of Electrical Slow-Wave Oscillations Regulates Sleep Drive in Drosophila. Current Biology. 2019;29(21):3611–3621.e3. doi:10.1016/j.cub.2019.08.070

28. French AS, Geissmann Q, Beckwith EJ, Gilestro GF. Sensory processing during sleep in Drosophila melanogaster. Nature. 2021;598(7881):479–482. doi:10.1038/s41586-021-03954-w

29. Shirangi TR, Stern DL, Truman JW. Motor control of Drosophila courtship song. Cell Rep. 2013;5(3):678–686. doi:10.1016/j.celrep.2013.09.039

30. Deutsch D, Clemens J, Thiberge SY, Guan G, Murthy M. Shared Song Detector Neurons in Drosophila Male and Female Brains Drive Sex-Specific Behaviors. Current Biology. 2019;29(19):3200–3215.e5. doi:10.1016/j.cub.2019.08.008

31. Trannoy S, Penn J, Lucey K, Popovic D, Kravitz EA. Short and long-lasting behavioral consequences of agonistic encounters between male Drosophila melanogaster. Proceedings of the National Academy of Sciences. 2016;113(17):4818–4823. doi:10.1073/pnas.1520953113

32. Jonsson T, Kravitz EA, Heinrich R. Sound production during agonistic behavior of male Drosophila melanogaster. Fly (Austin). 2011;5(1):29–38. doi:10.4161/fly.5.1.13713

33. Hendricks JC, Finn SM, Panckeri KA, et al. Rest in Drosophila Is a Sleep-like State. Neuron. 2000;25(1):129–138. doi:10.1016/S0896-6273(00)80877-6

34. Faville R, Kottler B, Goodhill GJ, Shaw PJ, van Swinderen B. How deeply does your mutant sleep? Probing arousal to better understand sleep defects in Drosophila. Sci Rep. 2015;5(1):8454. doi:10.1038/srep08454

35. Anthoney N, Tainton-Heap L, Luong H, et al. Experimentally induced active and quiet sleep engage non-overlapping transcriptional programs in Drosophila. eLife. 12:RP88198. doi:10.7554/eLife.88198

36. Huang S, Piao C, Zhao Z, et al. Enhanced memory despite severe sleep loss in Drosophila insomniac mutants. PLOS Biology. 2025;23(3):e3003076. doi:10.1371/journal.pbio.3003076

37. Ishikawa Y, Okamoto N, Yoneyama Y, Maeda N, Kamikouchi A. A single male auditory response test to quantify auditory behavioral responses in Drosophila melanogaster. J Neurogenet. 2019;33(2):64–74. doi:10.1080/01677063.2019.1611805

38. Anthropic. Claude.

39. JASP team. JASP. jasp-stats.org

40. Zepelin H, McDonald CS, Zammit GK. Effects of age on auditory awakening thresholds. J Gerontol. 1984;39(3):294–300. doi:10.1093/geronj/39.3.294

41. Stavropoulos N, Young MW. insomniac and Cullin-3 Regulate Sleep and Wakefulness in Drosophila. Neuron. 2011;72(6):964–976. doi:10.1016/j.neuron.2011.12.003

42. Li Q, Lim KY, Altawell R, et al. The Cul3 ubiquitin ligase engages Insomniac as an adaptor to impact sleep and synaptic homeostasis. PLOS Genetics. 2025;21(1):e1011574. doi:10.1371/journal.pgen.1011574

43. Bushey D, Huber R, Tononi G, Cirelli C. Drosophila Hyperkinetic Mutants Have Reduced Sleep and Impaired Memory. J Neurosci. 2007;27(20):5384–5393. doi:10.1523/JNEUROSCI.0108-07.2007

44. Ohashi TS, Ishikawa Y, Awasaki T, et al. Evolutionary conservation and diversification of auditory neural circuits that process courtship songs in Drosophila. Sci Rep. 2023;13:383. doi:10.1038/s41598-022-27349-7

45. Riabinina O, Dai M, Duke T, Albert JT. Active Process Mediates Species-Specific Tuning of *Drosophila* Ears. Current Biology. 2011;21(8):658–664. doi:10.1016/j.cub.2011.03.001

46. Baker CA, McKellar C, Pang R, et al. Neural network organization for courtship-song feature detection in *Drosophila*. Current Biology. 2022;32(15):3317–3333.e7. doi:10.1016/j.cub.2022.06.019

47. Raccuglia D, Suárez-Grimalt R, Krumm L, et al. Network synchrony creates neural filters promoting quiescence in Drosophila. Nature. 2025;646(8085):667–675. doi:10.1038/s41586-025-09376-2

48. Hulse BK, Haberkern H, Franconville R, et al. A connectome of the Drosophila central complex reveals network motifs suitable for flexible navigation and context-dependent action selection. Calabrese RL, Heinze S, Pipkin J, eds. eLife. 2021;10:e66039. doi:10.7554/eLife.66039

49. Pfeiffenberger C, Allada R. Cul3 and the BTB adaptor insomniac are key regulators of sleep homeostasis and a dopamine arousal pathway in Drosophila. PLoS Genet. 2012;8(10):e1003003. doi:10.1371/journal.pgen.1003003

50. Cirelli C, Bushey D, Hill S, et al. Reduced sleep in Drosophila Shaker mutants. Nature. 2005;434(7037):1087–1092. doi:10.1038/nature03486

51. Kempf A, Song SM, Talbot CB, Miesenböck G. A potassium channel β-subunit couples mitochondrial electron transport to sleep. Nature. 2019;568(7751):230–234. doi:10.1038/s41586-019-1034-5

52. Weiss JT, Blundell MZ, Singh P, Donlea JM. Sleep deprivation drives brain-wide changes in cholinergic presynapse abundance in Drosophila melanogaster. Proc Natl Acad Sci U S A. 121(13):e2312664121. doi:10.1073/pnas.2312664121

53. De Rubeis S, He X, Goldberg AP, et al. Synaptic, transcriptional and chromatin genes disrupted in autism. Nature. 2014;515(7526):209–215. doi:10.1038/nature13772

54. Dong Z, Chen W, Chen C, et al. CUL3 Deficiency Causes Social Deficits and Anxiety-like Behaviors by Impairing Excitation-Inhibition Balance through the Promotion of Cap-Dependent Translation. Neuron. 2020;105(3):475–490.e6. doi:10.1016/j.neuron.2019.10.035

55. Douglas CL, Vyazovskiy V, Southard T, et al. Sleep in Kcna2 knockout mice. BMC Biol. 2007;5(1):42. doi:10.1186/1741-7007-5-42

56. Cheng P, Qiu Z, Du Y. Potassium channels and autism spectrum disorder: An overview. Int J Dev Neurosci. 2021;81(6):479–491. doi:10.1002/jdn.10123

57. Xiao H, Xi K, Wang K, et al. Restoring the Function of Thalamocortical Circuit Through Correcting Thalamic Kv3.2 Channelopathy Normalizes Fear Extinction Impairments in a PTSD Mouse Model. Adv Sci (Weinh). 2023;11(9):2305939. doi:10.1002/advs.202305939

58. Rajkumar RP. Potassium channels in animal models of post-traumatic stress disorder: mechanistic and therapeutic implications. Front Cell Neurosci. 2024;18:1441514. doi:10.3389/fncel.2024.1441514

59. Freeman D, Waite F. Sleep and circadian difficulties in schizophrenia: presentations, understanding, and treatment. Psychol Med. 2025;55:e47. doi:10.1017/S0033291725000297

60. Devnani PA, Hegde AU. Autism and sleep disorders. J Pediatr Neurosci. 2015;10(4):304–307. doi:10.4103/1817-1745.174438

61. Spoormaker VI, Montgomery P. Disturbed sleep in post-traumatic stress disorder: Secondary symptom or core feature? Sleep Medicine Reviews. 2008;12(3):169–184. doi:10.1016/j.smrv.2007.08.008

62. Crasta JE, Gavin WJ, Davies PL. Expanding our understanding of sensory gating in children with autism spectrum disorders. Clin Neurophysiol. 2021;132(1):180–190. doi:10.1016/j.clinph.2020.09.020

63. Neylan TC, Fletcher DJ, Lenoci M, et al. Sensory gating in chronic posttraumatic stress disorder: reduced auditory p50 suppression in combat veterans. Biological Psychiatry. 1999;46(12):1656–1664. doi:10.1016/S0006-3223(99)00047-5

